# Transfer Learning to Task-Specific Learning: A Convolutional Neural Network for Differentiating Schizophrenia and Bipolar Disorder Using Structural MRI

**DOI:** 10.64898/2026.11.25.769207

**Authors:** Uwasila Binte Munir, Shamim Al Mamun

## Abstract

Deep learning has become increasingly popular in the diagnosis of neurobiological diseases owing to its strong predictive and pattern recognition ability. Although numerous studies have applied deep learning to neuroimaging data to distinguish patients with schizophrenia (SZ) from healthy controls (HC), very few have included patients with bipolar disorder (BD), even though such inclusion is essential for the clinically most relevant task of differentiating between the two psychotic disorders. In our previous work, we compared three pre-trained CNN models (VGG-16, MobileNet, and Xception) on gray matter volume (GMV) images, where Xception achieved the highest accuracy of 90.21% in classifying SZ, BD, and HC. As an extension of that work, this study proposes a CNN-based multiclass classifier, trained from scratch, to automatically diagnose SZ, BD, and HC from structural MRI (sMRI). In addition, three binary classifiers (SZ vs. BD, SZ vs. HC, and BD vs. HC) were trained with the same feature extraction subnetwork in order to investigate its efficacy in extracting discriminative features for every pair of groups. The models were evaluated on 195 subjects (65 per group) using 10-fold cross-validation. Experimental findings show that the proposed CNN outperformed all the pre-trained models in both the multiclass and binary tasks, achieving a mean accuracy of 95.01% and an AUC of 0.99 in the three-way classification, and accuracies of 96.24% (SZ vs. BD), 95.95% (SZ vs. HC), and 96.25% (BD vs. HC). These results indicate that a task-specific network can extract more discriminative features from GMV images than pre-trained ImageNet models.

## 1 Introduction

Bipolar disorder and Schizophrenia are two prevalent chronic mental disorders considered to be among the major global contributors to lifelong disability [1] [2]. Bipolar Disorder (BD) is a dreadful psychiatric condition diagnosed by symptoms such as mood swings, cyclic manic and depressive episodes, abrupt changes in behavior and energy level, etc. Approximately 2% of the world’s population suffers from BD and among them 25-60% attempt suicide in their lifetime [3] [4]. Schizophrenia is a severe mental illness often marked by symptoms such as persistent delusions and hallucinations, decreased mobility and quotidian functioning, restlessness, loss of reality, disorganized thinking, and behavior, etc [5]. According to WHO, more than 24 million people worldwide are suffering from schizophrenia and it is present as the main cause of about 10.1% of all suicide cases [6]. Statistics show that suicide ideation is more common among patients (both bipolar and schizophrenic) who are not taking proper treatments [6] [7]. So it is of utmost importance to properly diagnose and treat these patients before it’s too late.

Psychiatric disorders such as SZ and BD are usually diagnosed based on their clinical symptoms. Although traditional clinical assessment can readily detect the presence of an illness, discriminating between possible diagnoses is considerably more difficult, particularly in the early stages of SZ and BD [8]. Moreover, the two disorders share several clinical symptoms, such as cognitive impairment, which further complicates their differentiation [9]. In recent years, sMRI has proven to be an important means of aid in the process of clinical diagnosis and treatment of psychiatric disorders [10][11]. Machine learning (ML) algorithms have been widely explored to enable individual level diagnosis from sMRI. However, conventional ML methods rely on hand-crafted features such as local binary patterns (LBP) and histograms of oriented gradients (HOG), which capture mainly low-level information and often limit prediction accuracy [12] [13]. In contrast, convolutional neural networks (CNNs) learn complex discriminative features directly from the images, and previous studies have demonstrated their effectiveness in distinguishing patients with psychotic disorders (SZ and BD) from HC [14] [15].

In our previous study [16], we investigated whether transfer learning could be applied to this problem by comparing three pre-trained CNN models (VGG-16, MobileNet, and Xception) with frozen convolutional bases and modified dense layers on GMV images from the same cohort used in this study. Xception performed best, achieving an accuracy of 90.21% in the three way classification. However, these models were pre-trained on natural RGB images from ImageNet, whereas GMV images are single channel and spatially normalized. Consequently, the grayscale images had to be converted to RGB and resized to fit the pre-trained models, which adds no new information and may limit the extraction of domain specific features.

Motivated by these limitations, this study extends our previous work by proposing a CNN designed specifically for GMV images and trained from scratch. The main contributions of this work are as follows:

- A task specific CNN whose shared feature extraction subnetwork supports two classifiers: a multiclass classifier (SZ vs. BD vs. HC) and a binary classifier applied to three cases (SZ vs. BD, SZ vs. HC, and BD vs. HC), enabling both the clinically critical discrimination between the two disorders and the separation of each disorder from HC.
- A comprehensive comparison with the pre-trained models of our previous work [16] under the same dataset and evaluation protocol, demonstrating the advantage of task-specific learning over transfer learning for GMV based diagnosis.

## 2 Related works

Most existing studies on the automated diagnosis of psychotic disorders have focused on distinguishing SZ from HC, whereas only a few have included BD patients to address the clinically more relevant discrimination between SZ and BD. As these studies have been reviewed in detail in our previous work [16], only the most relevant deep learning approaches are summarized here.

Li et al. [15] proposed a CNN that classified first-episode psychosis (FEP), BD, and HC from GMV images with 99% accuracy. However, their cohort included only FEP patients, who represent an early and limited subset of the SZ population, and only 40 BD subjects, which restricts the generalizability of their findings to chronic SZ and to larger BD populations. Yang et al. [17] achieved a mean accuracy of 82.83% across three datasets using a capsule network ensemble on functional MRI. However, their study addressed only binary SZ vs. HC classification and did not include BD patients, leaving the clinically critical SZ vs. BD discrimination unexplored. Other studies have adopted transfer learning with models pre-trained on ImageNet [18] [19], which motivated our previous comparison of VGG-16, MobileNet, and Xception [16]. However, such models are trained on natural RGB images, which differ substantially from single-channel GMV images.

To the best of our knowledge, a CNN designed specifically for GMV images and evaluated on the classification of SZ, BD, and HC has not yet been explored. This study aims to address this gap.

## 3 Materials and Methods

### 3.1 Subjects

The sMRI image dataset we used in our study was acquired from Dryad Digital Repository. The dataset was collected and used after written informed consent was obtained from each subject prior to the start of the investigation and authorized by the Republic of Korea’s National Center for Mental Health’s Institutional Review Board (IRB approval number: 116271-2017-26) [20]. The dataset consists of 195 subjects which include BD (I & II), SZ, and HC (65 samples in each group). The demographic and clinical details of the participants are provided in our previous work [16].

### 3.2 MRI Pre-processing

The T1 images used in this study were pre-processed using Statistical Parametric Mapping (SPM8) toolkit. Initially, the raw images were segmented into Gray Matter(GM), White Matter(WM), and Cerebrospinal Fluid(CSF) by applying the DARTEL method existing in SPM8 software. Then, the segmented GM images were Normalized using the MNI (Montreal Neurological Institute) standard template. In addition, the resulting images were spatially smoothed using the half maximum Gaussian kernel. We have collected the pre-processed three-dimensional Gray Matter Volume (GMV) images from the repository and sliced the images through the Z dimension in order to create two-dimensional images. We could extract 121 two-dimensional images of size 121 × 145 × 1 from one three-dimensional image of size 121 × 145 × 121. Finally, we have removed the image slices with zero mean pixel values from our dataset. The purpose of slicing the images was to create a large dataset as it was needed to optimize and adjust a sizeable amount of parameters. After pre-processing, we could attain 17,386 sMRI images from all the subjects.

### 3.3 The Proposed CNN Architecture

The architecture of the proposed CNN is shown in Fig. 1. The model consists of four blocks: the input, a feature extraction subnetwork, fully connected layers, and the output. Its hyperparameters were finalized through random search [21] using KerasTuner.

**Fig. 1:**
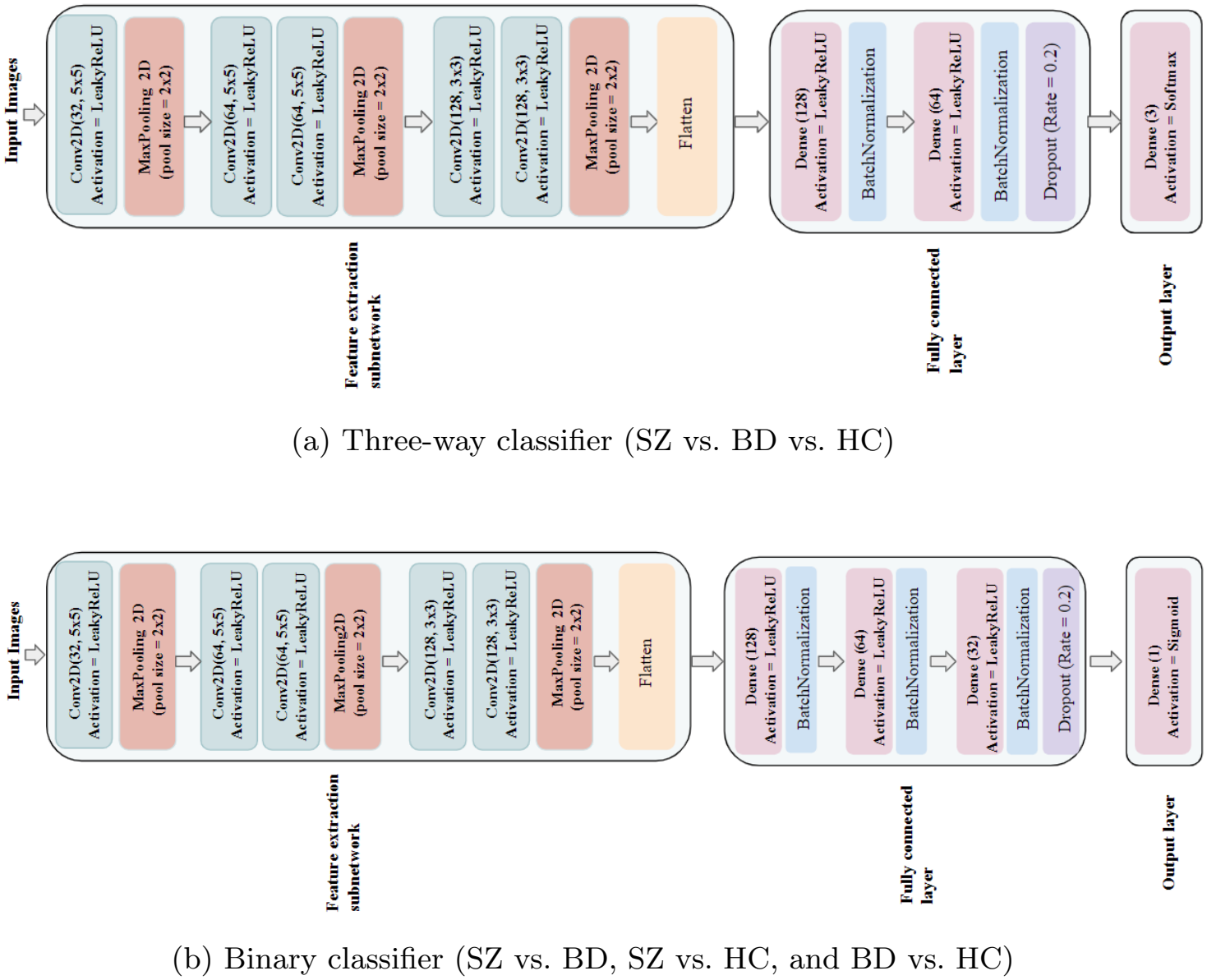
Architecture of the proposed CNN: (a) three-way classifier and (b) binary classifier. Both share the same feature extraction subnetwork and differ only in their fully connected and output layers.

#### Feature extraction subnetwork

The subnetwork takes a single-channel GMV slice of size 121 × 145 as input and consists of five convolutional layers, three max-pooling layers, and a flatten layer. The convolutional layers employ kernel sizes of 3 × 3 and 5 × 5, selected through hyperparameter search; these small kernels capture fine local patterns with relatively few parameters, while successive layers progressively enlarge the receptive field. Each 2 × 2 max-pooling layer halves the spatial dimensions of the feature maps, thereby reducing the computational cost and the number of parameters in the subsequent dense layers. Consequently, the input is transformed into a 15 × 18 × 128 feature map, which is flattened into a 34,560 dimensional feature vector. The subnetwork contains approximately 376,000 trainable parameters and is shared by both the three-way and binary classifiers.

#### Fully connected layers

The three-way classifier contains two dense layers with 128 and 64 neurons, using Leaky ReLU activation to increase the nonlinearity of the model. Dropout was applied to prevent overfitting by randomly deactivating neurons during training, and batch normalization was added to mitigate gradient dispersion, accelerate convergence, and reduce dependence on parameter initialization. The output layer uses a softmax function to produce the probability of each class.

#### Binary classifier

The binary classifier differs from the three-way classifier in two respects: it includes an additional dense layer with 32 neurons, and it uses a sigmoid function in the output layer instead of softmax.

#### Training

The models were trained using the Adam optimizer with a learning rate of 0.001 for its computational and memory efficiency. Categorical cross-entropy loss was used for the three-way classifier and binary cross-entropy loss for the binary classifier.

### 3.4 Experimental Details

To evaluate the proposed CNN, we compared it with the three pre-trained models from our previous work [16]: VGG-16, MobileNet, and Xception.

#### Evaluation protocol

All models were evaluated using 10 fold cross-validation. The 195 subjects were first divided into ten folds. In each iteration, the slices from one fold served as the test set and those from the remaining nine folds as the training set, and this process was repeated ten times.

#### Evaluation metrics

Model performance was measured using accuracy, precision, recall, and F1-score, averaged over the ten folds. In addition, the area under the ROC curve (AUC) was used to assess each model’s ability to distinguish between the target classes.

All models were trained with a batch size of 64 for 300 epochs. The feature maps produced by the feature extraction subnetwork are visualized in Fig. 2.

**Fig. 2:**
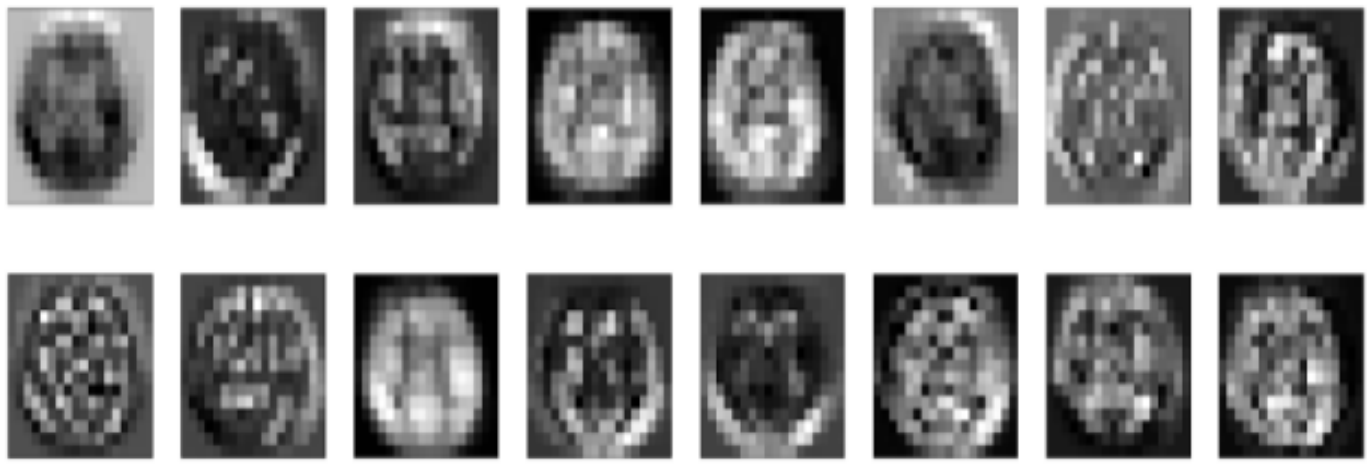
The visual representation of feature layer output

## 4 Experimental Result Analysis

The Experimental Result analysis focuses on two aspects: model validation and performance comparison.

### 4.1 Model Validation

Fig. 3 shows the training and validation curves of the proposed three-way classifier over 300 epochs. As shown in Fig. 3a, both the training and validation accuracy increase steadily and approach 1. Correspondingly, Fig. 3b shows that both losses decrease consistently toward 0, indicating continuous improvement in model performance until convergence at approximately 250 epochs. Although the validation curves fluctuate more than the training curves, both converge closely, suggesting that the model generalizes well without notable overfitting.

**Fig. 3:**
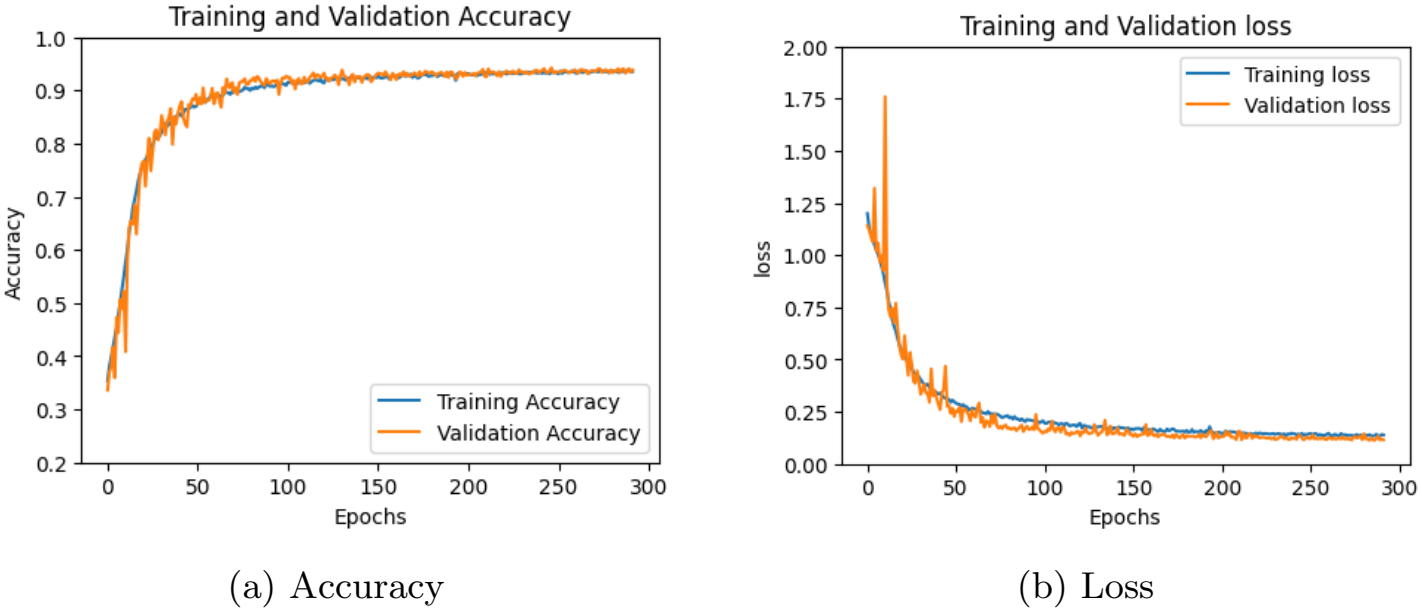
Training and validation curves of the proposed three-way classifier over 300 epochs.

### 4.2 Performance Comparison

To evaluate the effectiveness of the proposed CNN, its performance was compared with that of three pre-trained models: VGG-16, MobileNet, and Xception. The dataset comprises 5,798 slices from BD patients, 5,795 from SZ patients, and 5,793 from HC. All models were evaluated using 10 fold cross-validation, and their mean accuracy, precision, recall, F1-score, and AUC are reported for the three-way classification and for each binary classification task.

#### SZ vs. BD vs. HC

Table 1 presents the mean accuracy, precision, recall, and F1-score of the three-way classifiers. The proposed CNN outperformed all pre-trained models across every evaluation metric, achieving a mean accuracy of 95.01%, with a precision, recall, and F1-score of 97.46%, 93.79%, and 95.07%, respectively. Compared with Xception, the best-performing pre-trained model, the proposed CNN improved accuracy by 4.80 percentage points. This superior performance can be attributed to its ability to generalize well without overfitting, as reflected in the convergent training and validation curves in Fig. 3. Furthermore, the ROC curves in Fig. 4a show that the proposed CNN achieved the highest AUC of 0.99 among all classifiers.

**Table 1:** Performance of the classifiers for SZ vs. BD vs. HC (%).

| Models | Accuracy | Precision | Recall | f1-score |
|---|---|---|---|---|
| **Proposed CNN** | **95.01%** | **97.46%** | **93.79%** | **95.07%** |
| VGG-16 | 85.72% | 96.54% | 79.92% | 85.94% |
| MobileNet | 89.21% | 95.41% | 85.68% | 89.32% |
| Xception | 90.21% | 96.62% | 86.80% | 90.31% |

**Fig. 4:**
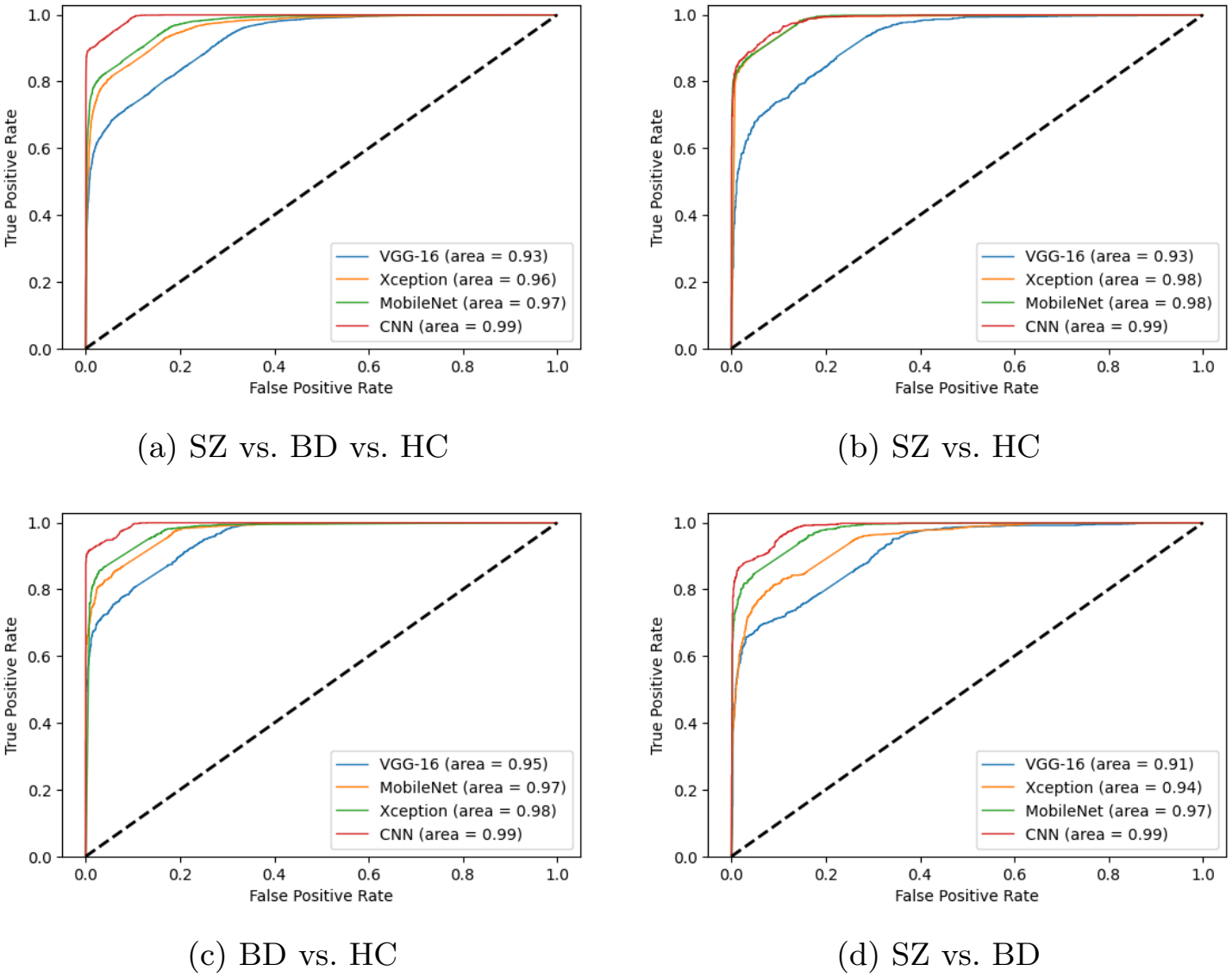
ROC curves of the proposed CNN and the pre-trained models for each classification task.

#### SZ vs. HC

As shown in Table 2, the proposed CNN achieved the highest accuracy (95.95%), precision (96.55%), recall (95.59%), and F1-score (96.06%) in distinguishing SZ from HC, exceeding Xception by 3.09 percentage points in accuracy. It also obtained the highest AUC among all classifiers (Fig. 4b).

**Table 2:** Performance of the classifiers for SZ vs. HC (%).

| Models | Accuracy | Precision | Recall | f1-score |
|---|---|---|---|---|
| **Proposed CNN** | **95.95%** | **96.55%** | **95.59%** | **96.06%** |
| VGG-16 | 90.31% | 87.27% | 95.50% | 91.14% |
| MobileNet | 91.99% | 91.73% | 93.12% | 92.09% |
| Xception | 92.86% | 93.84% | 92.32% | 93.07% |

#### BD vs. HC

Table 3 shows that the proposed CNN achieved the highest accuracy of 96.25%, together with the highest recall (97.62%) and F1-score (96.39%), improving accuracy by 2.48 percentage points over Xception. Although Xception obtained a slightly higher precision (95.68% vs. 95.20%), the proposed CNN yielded the highest AUC of 0.99, whereas all pre-trained models achieved AUC values above 0.95 (Fig. 4c).

**Table 3:** Performance of the classifiers for BD vs. HC (%).

| Models | Accuracy | Precision | Recall | f1-score |
|---|---|---|---|---|
| **Proposed CNN** | **96.25%** | 95.20 | **97.62%** | **96.39%** |
| VGG-16 | 90.55% | 86.93% | 96.02% | 91.24% |
| MobileNet | 92.77% | 93.84% | 92.16% | 92.99% |
| Xception | 93.77% | **95.68%** | 91.96% | 93.78% |

#### SZ vs. BD

For the clinically most relevant task, distinguishing SZ from BD, the proposed CNN achieved an accuracy, precision, recall, and F1-score of 96.24%, 96.50%, 96.23%, and 96.36%, respectively (Table 4), exceeding Xception by 4.85 percentage points in accuracy. Notably, the proposed CNN distinguished SZ from BD as accurately as it separated either disorder from HC, whereas all pre-trained models showed lower accuracy in this task than in the patient-versus-control tasks. The proposed CNN also achieved the highest AUC of 0.99 (Fig. 4d). Overall, the proposed CNN outperformed the pre-trained models in all classification tasks.

**Table 4:** Performance of the classifiers for SZ vs. BD (%).

| Models | Accuracy | Precision | Recall | f1-score |
|---|---|---|---|---|
| **Proposed CNN** | **96.24%** | **96.50%** | **96.23%** | **96.36%** |
| VGG-16 | 88.84% | 90.86% | 88.35% | 89.58% |
| MobileNet | 91.35% | 91.86% | 91.93% | 91.89% |
| Xception | 91.39% | 92.90% | 90.31% | 91.58% |

## 5 Conclusion

This study extends our previous work by proposing a task-specific CNN for the diagnosis of SZ, BD, and HC from sMRI derived GMV images, in which a shared feature extraction subnetwork supports both a three-way and a binary classifier. Compared with three pre-trained models (VGG-16, MobileNet, and Xception), the proposed three-way classifier achieved superior performance, with an accuracy of 95.01%, a precision of 97.46%, a recall of 93.79%, and an AUC of 0.99. The binary classifier likewise outperformed the pre-trained models in all three cases, with its largest margin in the clinically most relevant task of distinguishing SZ from BD (96.24% accuracy). These results demonstrate that a network designed specifically for GMV images extracts more discriminative features than models pre-trained on natural images, and highlight GMV as a valuable biomarker for the diagnosis and research of SZ and BD. Nevertheless, the proposed model cannot determine the stage of SZ or BD. Future work will therefore focus on developing a CNN that identifies both these disorders and their stage (early, middle, or late) from sMRI, as well as on evaluating the proposed model on independent external datasets to assess its generalization capability.

